# Organic Solvent Extraction Recovers Over 90% of Amphiphilic Diblock Elastin-Like Polypeptides from Waste Fractions Generated during Inverse Transition Cycling

**DOI:** 10.64898/2026.12.22.776252

**Authors:** Cassandra Volpe, Calleigh Wallace, Allyson Haner, Jing Wang

## Abstract

Elastin-like polypeptide diblock copolymers (ELP_BC_s) are promising biomaterials for therapeutic peptide delivery owing to their ability to be genetically fused to peptide therapeutics and self-assemble into micellar nanoparticles displaying peptide ligands. The lower critical solution temperature (LCST) behavior of ELPs enables purification by inverse transition cycling (ITC), a time- and cost-effective method exploiting reversible temperature- and salt-induced phase transitions. However, conventional ITC can be inefficient for purifying amphiphilic ELP_BC_s, as their hydrophobic blocks can promote insoluble aggregate formation during bacterial expression, whereas their hydrophilic blocks can hinder bulk aggregation during the ITC hot-spin step. One such construct, ELP_BC_–K_8_D_4_, comprises a hydrophobic block of 40 VPGXG repeats (X = W:V = 1:4), a hydrophilic block of 40 VPGSG repeats, and a hydrophilic K_8_D_4_ linker for surface display of peptide ligands. Conventional ITC yielded only 5–7 mg/L of purified ELP_BC_–K_8_D_4_. Here, we developed an integrated ITC–organic solvent extraction strategy to recover ELP_BC_–K_8_D_4_ from insoluble pellets generated during bacterial lysate clarification and supernatants discarded during the ITC hot-spin step. Screening nine organic solvent formulations revealed distinct extraction efficiencies and selectivities between these fractions. Isopropanol, ethanol, and n-butanol/acetonitrile mixtures recovered ELP_BC_–K_8_D_4_ from the insoluble fraction with yields exceeding 60 mg/L, whereas isopropanol and isopropanol/acetonitrile mixtures recovered approximately 30 mg/L from the hot-spin supernatant with high purity. Notably, fraction-specific extraction achieved substantially higher protein recovery and purity than direct extraction from crude bacterial lysates. Furthermore, ELP_BC_–K_8_D_4_ recovered through organic solvent extraction retained its thermoresponsive self-assembly properties, forming micellar nanoparticles 40–50 nm in diameter at physiological temperature. Collectively, this integrated purification strategy minimizes protein losses associated with conventional ITC and substantially improves the recovery of amphiphilic ELP_BC_s while preserving their self-assembly properties, thereby facilitating the production of ELP_BC_-based therapeutic peptide and protein conjugates.

## Introduction

Elastin-like polypeptides (ELPs) are bioinspired, repetitive polypeptides composed of the pentapeptide motif (VPGXG)_n_, where X represents a guest residue that can be any amino acid except proline, and n denotes the number of repeats [1]. Owing to their biocompatibility, biodegradability, and tunable physicochemical properties, ELP-based hydrogels and micellar nanoparticles have been extensively investigated as drug delivery systems and evaluated in various preclinical disease models, and several ELP-based peptide therapeutics have also advanced into clinical evaluation [1]. Compared with conventional drug delivery systems, ELPs offer the advantage of enabling genetic fusion with therapeutic proteins and peptides, producing precisely defined conjugates with a fixed stoichiometric ratio. One of the defining characteristics of ELPs is their lower critical solution temperature (LCST) behavior, in which they remain soluble below a characteristic transition temperature (Tt) and undergo reversible aggregation above this temperature. Modulating the guest-residue composition, polypeptide chain length, and arrangement of pentapeptide repeats enables precise control over Tt, providing considerable flexibility in tailoring ELP properties for drug delivery and other biomedical applications [1]. For example, combining hydrophilic and hydrophobic ELP blocks with relatively high and low transition temperatures, respectively, can generate amphiphilic ELP diblock copolymers (ELP_BC_s) that self-assemble into micellar nanoparticles under physiological conditions.

The thermos-responsive properties of ELPs also facilitate their purification from recombinant bacterial expression systems. Inverse transition cycling (ITC) is among the most widely used purification methods for ELPs and their fusion proteins. This method exploits the reversible phase transition of ELPs through repeated cycles of temperature- and salt-induced aggregation and resolubilization. Following bacterial cell lysis, the crude lysate is typically centrifuged at 4 °C to separate soluble proteins from insoluble cellular components. The clarified supernatant containing soluble ELPs is then subjected to two or three rounds of ITC, each consisting of a hot spin followed by a cold spin. During the hot-spin step, salts such as sodium chloride or ammonium sulfate are added to lower the transition temperature, and the sample is heated, typically to ∼65 °C, to induce ELP aggregation. Subsequent centrifugation at an elevated temperature, ∼40 °C, separates aggregated ELPs into the pellet while soluble contaminants remain in the supernatant. During the cold-spin step, the ELP-enriched pellet is resuspended in ice-cold buffer to promote resolubilization, followed by centrifugation at 4 °C to remove insoluble impurities. Repeating these steps progressively enriches the target ELP (**Figure 1**). Previous studies have demonstrated the effectiveness of ITC for purifying ELPs and their conjugates with proteins or water-soluble peptides [2-4]. Compared with chromatography-based purification, ITC offers a relatively simple, time-efficient, and cost-effective method for recovering ELPs from soluble bacterial lysate fractions.

**Figure 1:**
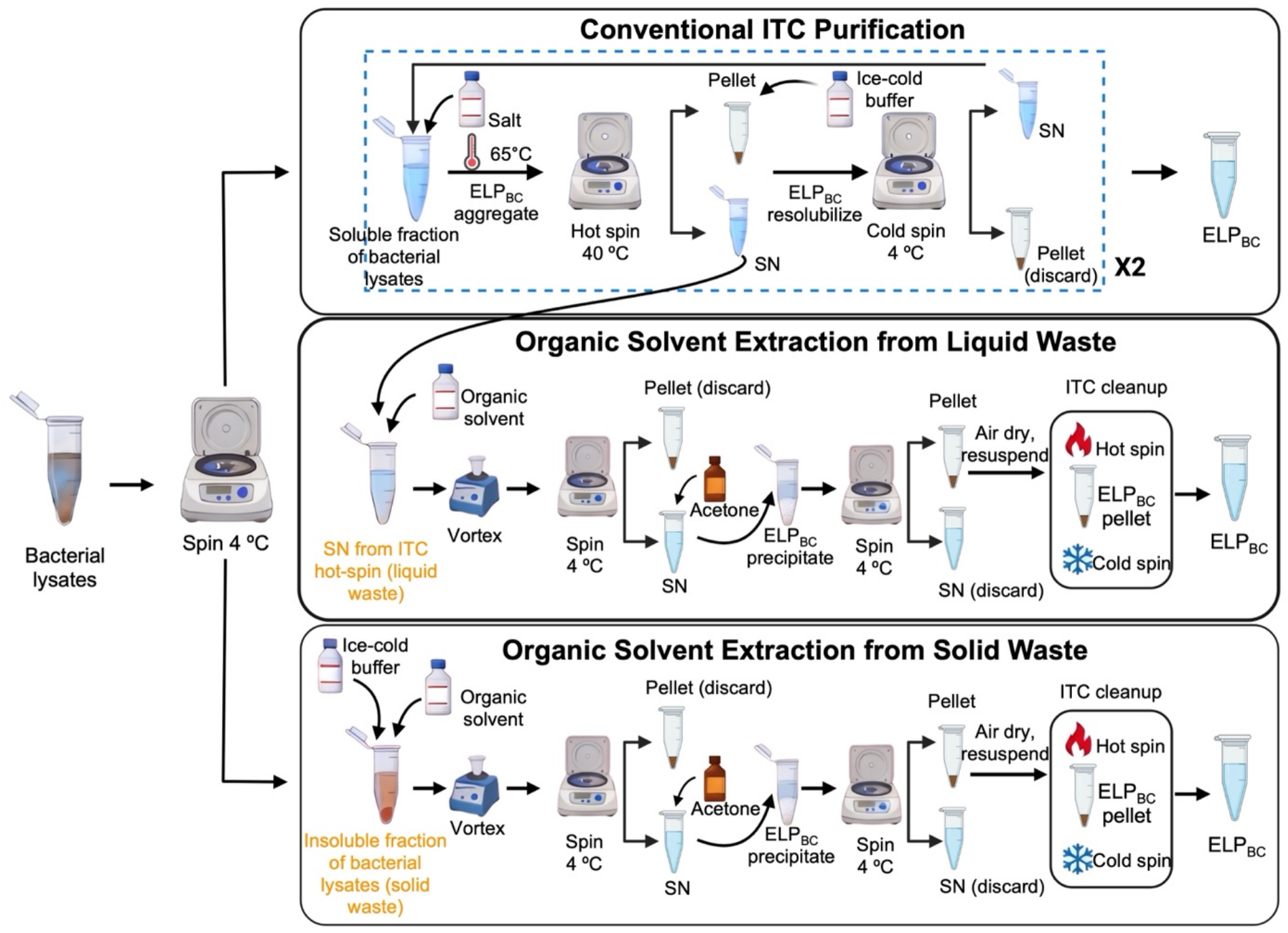
Schematic illustration of the integrated ITC–organic solvent extraction workflow for recovering ELP_BC_– K_8_D_4_ from solid and liquid waste fractions generated during conventional ITC purification. Following bacterial cell lysis and centrifugation, the soluble fraction was subjected to two rounds of conventional ITC. The insoluble pellet generated during bacterial lysate clarification (solid waste) and the supernatant discarded during the ITC hot-spin step (liquid waste) were collected for ELP_BC_–K_8_D_4_ recovery by organic solvent extraction. Each waste fraction was treated with an optimized organic solvent formulation, followed by centrifugation and acetone-induced precipitation of the extracted proteins. The resulting protein pellets were collected, air-dried, resuspended in ice-cold buffer, and subjected to an additional ITC cycle to remove residual impurities. ITC: inverse transition cycling; ELP_BC_: elastin-like polypeptide diblock copolymer; SN: supernatant.

Despite these advantages, the efficiency of ITC depends strongly on the physicochemical characteristics of the target ELP. Constructs with highly hydrophobic or hydrophilic ELP blocks may exhibit phase-transition behaviors that complicate efficient aggregation and resolubilization under conventional ITC conditions. Furthermore, ITC primarily recovers ELPs present in the soluble fraction of bacterial lysates and is generally ineffective for recovering ELPs that form insoluble aggregates or inclusion bodies during bacterial expression. These limitations are particularly pronounced for amphiphilic ELP_BC_s. One such construct consists of a hydrophobic ELP block containing 40 repeats of the VPGXG motif, where X = W: V = 1: 4, and a hydrophilic block containing 40 repeats of the VPGSG motif. ELP_BC_ polymers self-assemble into 40-50 nm micellar nanoparticles at the physiological temperature. Conjugation of hydrophobic peptide ligands to ELP_BC_ via a hydrophilic K_8_D_4_ linker enables the surface display of otherwise water-insoluble peptides on micellar nanoparticles upon self-assembly in aqueous environments [5-7]. This ELP_BC_–K_8_D_4_ nanoparticle platform therefore offers opportunities for screening peptide ligands with desired biological activities and delivering these therapeutic peptides in vivo. However, the high hydrophobicity of the tryptophan (W)- and valine (V)-containing ELP block promotes protein aggregation during bacterial expression, leading to accumulation in the insoluble fraction of bacterial lysates and substantial protein losses prior to ITC purification [8]. Conversely, the hydrophilic serine (S)-containing ELP block exhibits a transition temperature exceeding 80 °C, which may hinder complete aggregation and precipitation of ELP_BC_–K_8_D_4_ under conventional ITC hot-spin conditions [5-7]. Consequently, a substantial proportion of the conjugates remains in the supernatant after the hot-spin step and is subsequently discarded. Together, these limitations contribute to low purification yields and considerable losses of recombinant ELP_BC_-K_8_D_4_ proteins during conventional ITC.

Organic solvent extraction offers an alternative approach for recovering ELPs that are difficult to purify through temperature-induced phase transitions. Previous studies have demonstrated that appropriately selected organic solvents can selectively solubilize ELPs directly from bacterial cells or cell lysates [9-12]. Following extraction and centrifugation, the ELP-containing organic supernatant can be collected, and the dissolved proteins can be recovered by precipitation with organic anti-solvents such as acetone or acetonitrile. Subsequent centrifugation, solvent removal, and resuspension in aqueous buffer yield purified ELPs. Alternatively, aqueous back-extraction can be performed by adding a small volume of water and an appropriate anti-solvent, such as ethyl acetate or diethyl ether, to promote the transfer of ELPs from the organic phase into an aqueous phase. This approach has been successfully applied to monoblock ELPs with diverse physicochemical properties, including hydrophobic ELPs with the sequence (VPGVG)_n_, hydrophilic ELPs with the sequence (VPGSG)_n_, acidic ELPs with the sequence (VPGXG)_n_, where X = V: I: E = 1: 3: 1, and basic ELPs with the sequence (VPGXG)_n_, where X = V: H: G: A = 1: 2: 1: 1. It also successfully isolated these ELPs inserted with a K_4_ linker in the middle or fused with proteins at the end [9-12]. Previous studies have demonstrated that optimized organic extraction procedures can yield ELPs with high purity [11]. However, the applicability of organic extraction to amphiphilic, micelle-forming ELP_BC_s remains insufficiently explored.

In this study, we developed an integrated ITC–organic extraction strategy to improve the recovery of ELP_BC_–K_8_D_4_. Two major sources of protein loss during conventional purification were investigated: insoluble pellets generated during bacterial lysate clarification and supernatants discarded following the ITC hot-spin step. Nine organic solvents and solvent combinations were evaluated for their ability to extract ELP_BC_-K_8_D_4_ from each fraction and the resulting protein recovery was quantified by SDS-PAGE. We identified distinct optimal solvent mixtures for the insoluble lysate pellets and ITC hot-spin supernatants, demonstrating that extraction conditions should be tailored to the physicochemical characteristics of individual purification fractions (**Figure 1**). ELP_BC_-K_8_D_4_ recovered through optimal organic extraction was further measured by dynamic light scattering (DLS) to validate their micelle-forming in aqueous solution at 37ºC.

## Materials and Methods

### Materials

Terrific broth, Luria-Bertani broth, isopropyl β-D-1-thiogalactopyranoside (IPTG), L-rhamnose monohydrate, EZ-Run pre-stained protein ladder, Laemmli SDS sample buffer, Coomassie Brilliant Blue G-250 solution, GeneJET Gel Extraction Kit, SYBR Safe DNA Gel Stain, and all the organic solvents were purchased from Fisher Scientific. Poly(ethyleneimine) (PEI) solution, sodium chloride, kanamycin disulfate were obtained from Millipore-Sigma. Chloramphenicol was obtained from Sigma-Aldrich. *Lemo21(DE3)* competent *E. coli*, NEB 10-beta competent *E. coli*, BseRI, BglI, AcuI, NdeI, T4 DNA ligase, T4 polynucleotide kinase, Quick CIP, ATP, and 1 kb Plus DNA Ladder were obtained from New England Biolabs (NEB). Criterion 4–20% Tris-HCl protein gels were obtained from Bio-Rad. Oligonucleotides were from IDT.

### Plasmid construction

A modified pET-24a vector, designated JMD2, and JMD2 constructs encoding ELP_BC_ conjugate proteins were kindly provided by Dr. Ashutosh Chilkoti’s group at Duke University. The JMD2 vector contains two engineered restriction sites, AcuI and BseRI, along with a leader sequence encoding methionine (Met) and a trailer sequence encoding glycine followed by two stop codons (Gly-Stop-Stop). ELP_BC_ consists of 40 repeats of VPGXG (X = W: or V = 1:4) at the N-terminus and 40 repeats of VPGSG at the C-terminus. Oligonucleotides encoding the desired K_8_D_4_ peptides were inserted downstream of the ELP_BC_ coding sequence through a two-step cloning procedure to generate plasmids expressing ELP_BC_-K_8_D_4_ conjugate proteins.

In the first step, peptide-encoding oligonucleotides were inserted into the JMD2 vector. Briefly, 1–2 µg of JMD2 plasmid DNA was digested with 2 µL of BseRI (10 U) in a 30 µL solution containing 1× rCutSmart™ buffer at 37°C for 15 min. Subsequently, 5 µL of NdeI (100 U), 1 µL of 10× rCutSmart™ buffer, and 4 µL of RNase- and DNase-free water were added. The solution was incubated at 37°C for 6 h, followed by heat inactivation at 80°C for 20 min in a thermocycler. To prevent vector self-ligation, 1 µL of quick calf intestinal alkaline phosphatase (CIP, 5 U) was added and incubated at 37°C for 20 min to remove 5′-phosphate groups from the digested vector. This was followed by incubation at 80°C for 20 min to heat inactivate quick CIP. Meanwhile, complementary forward and reverse oligonucleotides encoding the desired peptides were annealed to generate double-stranded DNA (dsDNA). Briefly, the oligonucleotides (10 µM each) were mixed in 20 µL of T4 polynucleotide kinase (PNK) buffer, heated to 95°C for 2 min, and gradually cooled to room temperature over 2 h. The annealed dsDNA (20 µL) was then mixed with 3 µL of ATP (10 mM), 1 µL of T4 PNK, 1 µL of 10× T4 PNK buffer, and 5 µL of RNase- and DNase-free water. The mixture was incubated at 37°C for 30 min, followed by heat inactivation at 65°C for 20 min. T4 PNK catalyzes the transfer of phosphate groups from ATP to the 5′-hydroxyl termini of dsDNA, enabling subsequent DNA ligation.

For ligation, approximately 0.3 µg of restriction-digested JMD2 vector was combined with 2 µg of phosphorylated peptide-encoding dsDNA and 1 µL of T4 DNA ligase in 20 µL solution containing 1× T4 DNA ligase buffer. The ligation reaction was incubated at 16°C for 16 h, followed by heat inactivation at 60°C for 10 min. The ligation products were transformed into high-efficiency NEB 10-beta competent *E. coli* cells (New England Biolabs) according to the manufacturer’s instructions. Briefly, competent cells were thawed on ice for 10 min, and 25 µL was transferred into a prechilled 1.5 mL microcentrifuge tube. Subsequently, 3 µL of the ligation mixture was added, gently mixed by tapping 3–5 times, and incubated on ice for 30 min. The cells were heat-shocked at 42°C for 30 s in a water bath and immediately returned to ice for 5 min. Following the addition of 450 µL of NEB 10-beta Outgrowth Medium, the cells were recovered at 37°C for 1 h with shaking. Aliquots (50–100 µL) of the transformed cells were spread onto LB agar plates containing 50 µg/mL kanamycin and incubated overnight at 37°C. Two to three individual colonies were selected and inoculated into 10 mL of LB medium supplemented with 50 µg/mL kanamycin. The cultures were grown overnight at 37°C with shaking at 200–250 rpm. For long-term storage, 500 µL of each bacterial culture was mixed with 500 µL of sterile 50% (v/v) glycerol and stored at −80°C. Plasmid DNA was isolated from the remaining cultures using the GeneJET Plasmid Miniprep Kit (Thermo Fisher Scientific) according to the manufacturer’s instructions. The isolated plasmids were subjected to Sanger sequencing using the PETFOR primer (5′-TAATACGACTCACTATAGGG-3′), which anneals to the T7 promoter region upstream of the inserted sequence. Clones containing the correct peptide-encoding inserts, as confirmed by sequencing, were selected for the subsequent cloning step.

In the second step, a JMD2 plasmid fragment encoding ELP_BC_ was fused with a JMD2 plasmid fragment encoding a short K_8_D_4_ peptide to generate JMD2 plasmids encoding ELP_BC_-K_8_D_4_ using recursive directional ligation by plasmid reconstruction (PRe-RDL), as previously described [5-7]. Briefly, 1–2 µg of JMD2 plasmids encoding ELP_BC_ were digested with 1 µL of AcuI (5 U) and 1 µL of BglI (10 U) in a 20 µL reaction containing 1× NEBuffer™ r3.1. Meanwhile, 1–2 µg of JMD2 plasmids encoding short peptides were digested with 1 µL of BseRI (5 U) and 1 µL of BglI (5 U) in a 20 µL reaction containing 1× NEBuffer™ r3.1. Both reactions were incubated at 37°C for 2 h, followed by heat inactivation at 65°C for 20 min. The digested plasmids were separated by electrophoresis on a 1% (w/v) agarose gel containing 1× SYBR Safe DNA Gel Stain. The ∼3.5 kb band from the digested JMD2 plasmids encoding ELP_BC_ was excised and designated fragment A, while the ∼3.1 kb band from the digested JMD2 plasmids encoding short K_8_D_4_ peptides was excised and designated fragment B. Both DNA fragments were purified using the GeneJET Gel Extraction Kit (Thermo Fisher Scientific) and quantified using a NanoDrop 2000 spectrophotometer.

For ligation, 5–10 ng each of fragments A and B were mixed with 1 µL of T4 DNA ligase (2,000 U) in a 30 µL reaction containing 1× T4 DNA ligase buffer. The reaction was incubated at 16°C for 16 h, followed by heat inactivation at 65°C for 10 min. The ligation mixture was then transformed into chemically competent *Lemo21(DE3)* cells following the manufacturer’s instructions. Briefly, 25 µL of competent cells were transferred into a prechilled 1.5 mL tube on ice, followed by the addition of 2–3 µL of the ligation mixture. The cells were gently tapped 3–5 times to mix and incubated on ice for 30 min. The mixture was then heat-shocked at 42°C for 10 s and immediately returned to ice for 5 min. Subsequently, 450 µL of SOC medium was added, and the cells were incubated at 37°C for 1 h with shaking at 200–250 rpm. Following recovery, 50–250 µL of the transformed cells were spread onto LB agar plates containing 50 µg/mL kanamycin and 30 µg/mL chloramphenicol. Two to three individual colonies were selected and inoculated into 10 mL of LB medium supplemented with 50 µg/mL kanamycin and 30 µg/mL chloramphenicol. The cultures were grown overnight at 37°C with shaking at 200–250 rpm. For long-term storage, 500 µL of each bacterial culture was mixed with 500 µL of sterile 50% (v/v) glycerol and stored at −80°C. Plasmid DNA was isolated from the remaining cultures using the GeneJET Plasmid Miniprep Kit (Thermo Fisher Scientific). The isolated plasmids were subjected to Sanger sequencing using the PETFOR primer (5′-TAATACGACTCACTATAGGG-3′) and PETREV primer (5′-GCTAGTTATTGCTCAGCGG-3′), which anneal to the T7 promoter region upstream of the inserted sequence and the T7 terminator region downstream of the cloning site, respectively. Clones containing the correct peptide-encoding inserts, as confirmed by sequencing, were selected for the subsequent cloning step.

### Protein expression and cell lysis

*Lemo21(DE3)* cells were inoculated from frozen stocks stored at −80°C by transferring a small amount of cells using a sterile 200 µL pipette tip into 20 mL of Terrific Broth (TB) supplemented with 100 µM L-rhamnose, 50 µg/mL kanamycin, and 30 µg/mL chloramphenicol. The starter culture was incubated at 37°C with shaking at 250 rpm for 24 h. The entire 10 mL starter culture was then transferred into 1 L of TB supplemented with the same concentrations of L-rhamnose, kanamycin, and chloramphenicol. The cells were cultured at 37°C with shaking at 250 rpm for 24 h. Subsequently, IPTG was added to a final concentration of 0.1 mM to induce protein expression, and the cells were incubated at 37°C with shaking for an additional 24 h. Cells were harvested by centrifugation at 15,000 rpm for 10 min using a Beckman Coulter Avanti J-E floor centrifuge. Cell pellets obtained from 1 L of culture were resuspended in 20 mL of ice-cold phosphate-buffered saline (PBS) and stored at −80°C until use. Following thawing, the cells were lysed by sonication at 75% amplitude using 10 s pulses separated by 20 s rest intervals for a total sonication time of 5 min using a sonicator (Vibra-Cell, Sonics & Materials, Inc., Newtown, CT, USA). Subsequently, 2 mL of 10% polyethyleneimine (PEI) was added to 25– 30 mL of bacterial lysate. The mixture was vortexed thoroughly and centrifuged at 15,000 rpm for 15 min at 4°C using a Beckman Coulter Avanti J-E centrifuge.

### ELP_BC_-K_8_D_4_ purification by ITC

The soluble fraction of the bacterial lysate was first subjected to a thermal clarification step by incubation at 65°C for 15 min, followed by cooling on ice for 30 min. This step can heat-denature host cell proteins, causing them to aggregate and pellet during centrifugation, while the ELP remains sufficiently soluble/recoverable in the supernatant. The sample was then centrifuged at 15,000 rpm for 15 min at 4°C using a Sorvall RC-5B Superspeed centrifuge. The supernatant was transferred to a new tube and subjected to the first round of inverse transition cycling (ITC). For the first hot-spin step, solid NaCl was added to the supernatant to achieve a final concentration of 5 M. The sample was incubated at 65°C for 15 min and then centrifuged at 15,000 rpm for 15 min at 40°C using an Avanti J-E centrifuge. The resulting pellet was collected for the cold-spin step and resuspended in 5 mL of ice-cold PBS. The suspension was thoroughly vortexed and rotated overnight at 4°C.

The following day, the sample was centrifuged at 15,000 rpm for 15 min at 4°C, and the supernatant was collected for a second round of ITC purification. For the second hot-spin step, solid NaCl was added to the supernatant to achieve a final concentration of 3 M. The sample was incubated at 65°C for 15 min and then centrifuged at 15,000 rpm for 15 min at 40°C using a Beckman Coulter Avanti J-E centrifuge. For the subsequent cold-spin step, the pellet was collected and resuspended in 2 mL of water, vortexed thoroughly, transferred to 2 mL microcentrifuge vials, and rotated at 4°C for at least 2 h. The sample was then centrifuged at 15,000 rpm for 10 min at 4°C using an Eppendorf 5417C centrifuge, and the resulting supernatant containing purified ELP was collected.

### Recovery of ELP_BC_–K_8_D_4_ from ITC waste fractions by organic solvent extraction

Waste fractions generated during conventional ITC purification were processed as follows. The insoluble fraction of the bacterial lysate obtained from a 1 L culture was resuspended in PBS buffer to a final volume of 15 mL. Supernatant waste fractions generated during the hot-spin steps of two consecutive ITC cycles were combined, yielding ∼30 mL of hot spin supernatant per 1 L culture. An equal volume of the indicated organic solvent was added separately to each ITC waste fraction. Following solvent addition, the samples were vortexed for 2 min and incubated at room temperature for an additional 5 min. The mixtures were then centrifuged at 4,500 rpm for 15 min at room temperature using a Thermo Fisher Scientific Legend XTR benchtop centrifuge. The resulting supernatants were transferred to fresh tubes and mixed with 2.3 volumes of acetone to precipitate ELP_BC_-K_8_D_4_. The mixtures were vortexed for 2 min, incubated at room temperature for an additional 5 min, and centrifuged at 4,500 rpm for 15 min. The supernatants were discarded, and the resulting protein pellets were dried overnight in a chemical fume hood. The following day, each pellet was resuspended in approximately 1 mL of PBS and further purified by one additional round of ITC.

### SDS-PAGE

Protein samples were analyzed by sodium dodecyl sulfate-polyacrylamide gel electrophoresis (SDS-PAGE) using Criterion 4–20% Tris-HCl polyacrylamide gels (Bio-Rad, Cat. No. 3450032). Approximately 10 µL of each protein sample was mixed with 2 µL of 6× Laemmli sample buffer containing β-mercaptoethanol and heated at 95°C for 5 min prior to loading. Equal sample volumes were loaded. Electrophoresis was performed at 145 V for 75 min using 1× Tris-glycine-SDS running buffer. Gels were stained with G-bioscience Coomassie Brilliant Blue G-250 solution overnight at room temperature with gentle agitation and destained with deionized (DI) water for 30 min, with the water replaced every 5 min. Gels were imaged using a ChemiDoc imaging system (Bio-Rad Laboratories). Apparent protein molecular weights were estimated by comparison with an EZ-Run prestained protein ladder using Image Lab software (Bio-Rad Laboratories).

### ELP_BC_ quantification by NanoDrop 2000

Protein concentrations were determined by measuring absorbance at 280 nm using a NanoDrop 2000 spectrophotometer. Endotoxin-free water was used as the blank. The theoretical molecular weight (33.4 kDa) and molar extinction coefficient (45,490 M^−1^ cm^−1^) of ELP_BC_-K_8_D_4_ were entered into the NanoDrop software to calculate protein concentrations. Protein purity was estimated by analyzing the band intensities of SDS-PAGE gels using Image Lab software. The recovered mass of ELP_BC_-K_8_D_4_ was estimated by multiplying the measured protein concentration by the final sample volume, dilution factor, and relative protein purity determined from SDS-PAGE analysis.

### ELP_BC_ measurement by dynamic light scattering (DLS)

The hydrodynamic radius (R_h_) of ELP_BC_-K_8_D_4_ was determined using a DynaPro NanoStar (Wyatt Technology). Protein samples were diluted in DI water prior to analysis. Measurements were performed at 37°C to characterize the hydrodynamic radii of 20 µM of ELP_BC_-K_8_D_4_ micelles. Ten acquisitions were collected for each measurement.

## Results

### Conventional ITC yields limited amounts of ELP_BC_-K_8_D_4_ from the soluble fraction of bacterial lysate

Although certain ELP_BC_s can be efficiently purified using conventional ITC, achieving yields of 100–120 mg/L [13], the amphiphilic ELP_BC_–K_8_D_4_, with the sequence (VPGXG)_40_(VPGSG)_40_–K_8_D_4_ from the N- to C-terminus, where X = W: V = 1: 4, exhibited substantially lower recovery, with conventional ITC yielding approximately 7 mg of purified protein per liter of bacterial culture (**Table 1**).

**Table 1.** Purity and recovery yields of ELP_BC_–K_8_D_4_ extracted from the pellet fractions of bacterial lysate (solid waste) and the discarded hot-spin supernatant generated during ITC purification (liquid waste) of 1 L of bacterial culture. For comparison, conventional ITC yielded approximately 7 mg/L of purified ELP_BC_–K_8_D_4_.

| **Solvents used for extracting ELP<sub>BC</sub>-K<sub>8</sub>D<sub>4</sub>** | **Pellet fractions of bacterial lysates (solid waste)** |  | **Supernatant fractions of ITC hot spin (liquid waste)** |  |
|  | **ELP<sub>BC</sub>-K<sub>8</sub>D<sub>4</sub> purity, %** | **ELP<sub>BC</sub>-K<sub>8</sub>D<sub>4</sub> yield, mg/L** | **ELP<sub>BC</sub>-K<sub>8</sub>D<sub>4</sub> purity, %** | **ELP<sub>BC</sub>-K<sub>8</sub>D<sub>4</sub> yield, mg/L** |
|---|---|---|---|---|
| IPA | 46.3 | 62.4 | 75 | 28.9 |
| EtOH | 51.0 | 66.2 | 31 | 66.9 |
| nBuOH + IPA (1: 2) | 36.8 | 45.4 | 69 | 19.1 |
| nBuOH + EtOH (1: 2) | 45.4 | 52.5 | 25 | 55.1 |
| nBuOH + Ace (1: 2) | 57.5 | 32.4 | 5 | 3.1 |
| nBuOH + ACN (1: 1) | 46.5 | 74.2 | 71 | 17.5 |
| IPA + EtOH (1: 1) | 43.4 | 31.3 | 54 | 18.8 |
| IPA + Ace (1: 1) | 50.8 | 38.5 | 21 | 35.6 |
| IPA + ACN (1: 1) | 40.6 | 58.9 | 73 | 31.0 |

Three potential mechanisms may account for the low recovery of ELP_BC_–K_8_D_4_ during conventional ITC (**Figure 2**). First, these protein polymers may form insoluble intracellular aggregates during recombinant expression due to the low transition temperature of their hydrophobic ELP blocks containing tryptophan (W) and valine (V) as guest residues. Previous studies have reported substantial losses of monoblock ELP (VPGVG)_n_ in the insoluble fraction of bacterial lysates during ITC purification, suggesting their propensity to form insoluble aggregates during recombinant expression in *E. coli* [8]. Additionally, the bulky, aromatic side chain of tryptophan (W) may further promote intermolecular association through hydrophobic and aromatic interactions, further facilitating protein aggregation. Consequently, a substantial fraction of the recombinantly expressed ELP_BC_–K_8_D_4_ may be discarded along with insoluble cellular debris during bacterial lysate clarification by centrifugation (**Figure 2A**). Second, efficient aggregation of ELP_BC_s during the hot spin of ITC relies on sufficient dehydration of the protein polymers upon salt addition (e.g., NaCl) and heating (e.g., at 65 °C). However, the hydrophilic (VPGSG)_n_ blocks may remain sufficiently hydrated under these conditions to hinder bulk phase separation and precipitation. Additionally, a substantial fraction of ELP_BC_–K_8_D_4_ may remain dispersed as micellar nanoparticles, with hydrated hydrophilic coronas stabilizing the hydrophobic cores and preventing further aggregation. These colloidally stable micelles may not precipitate efficiently during centrifugation, resulting in substantial protein losses in the supernatant discarded during the hot spin of ITC (**Figure 2B**). Third, incomplete resolubilization of ELP_BC_s at low temperatures (e.g., 4 °C), particularly those containing highly hydrophobic ELP blocks, may lead to the persistence of insoluble aggregates that are subsequently discarded in the pellet during the cold spin of ITC, further contributing to protein loss (**Figure 2C**).

**Figure 2.**
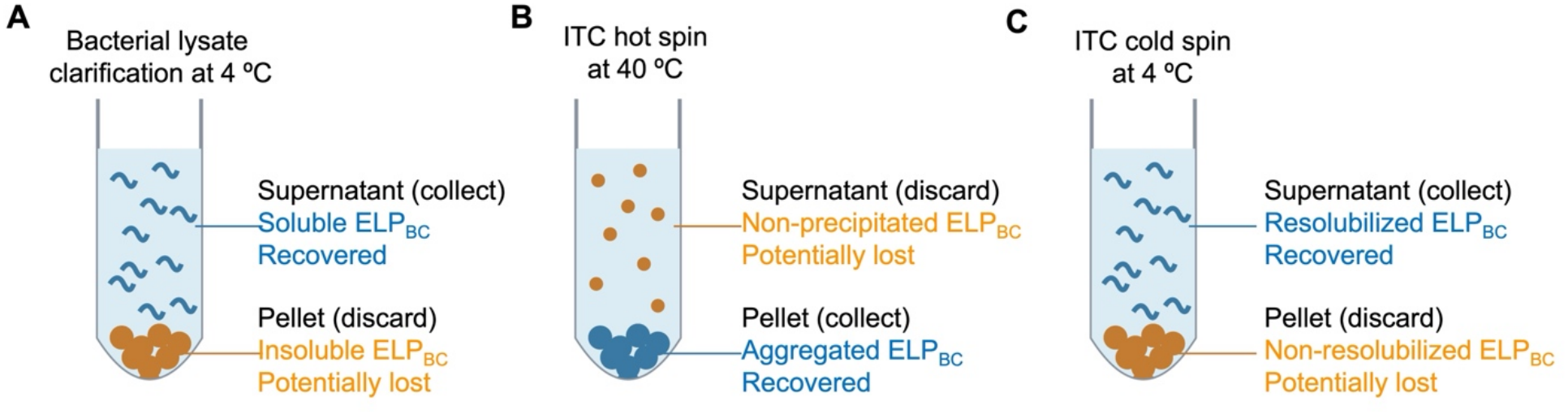
Schematic illustration of three potential sources of ELP_BC_ loss during conventional ITC purification: (A) insoluble aggregate formation during bacterial expression, resulting in protein loss during bacterial lysate clarification; (B) incomplete bulk aggregation during the ITC hot-spin step, resulting in protein retention in the discarded supernatant; and (C) incomplete resolubilization during the ITC cold-spin step, resulting in protein loss in the discarded pellet. Recovered and potentially lost ELP_BC_s are depicted in blue and orange, respectively. ELP_BC_: elstin-like polypeptide diblock copolymer; ITC: inverse transition cycling.

### Organic solvent extraction enables efficient recovery of ELP_BC_–K_8_D_4_ from both solid and liquid waste fractions generated during conventional ITC

To test these hypotheses and recover ELP_BC_–K_8_D_4_, we employed an organic solvent-based extraction method to process both the solid and liquid waste fractions generated during conventional ITC purification. First, the solid waste fractions of cell lysates obtained from 1 L of bacterial culture were resuspended in 15 mL of PBS. The resuspended solid waste and liquid waste fractions (approximately 30 mL per liter of bacterial culture) were separately mixed thoroughly with organic solvents or solvent mixtures to extract ELP_BC_–K_8_D_4_. Following centrifugation, the resulting supernatants were collected and mixed with acetone to precipitate the extracted proteins. The protein precipitates were subsequently collected by centrifugation, air-dried, and resuspended in ice-cold PBS. The recovered proteins were then subjected to one additional round of ITC to remove residual impurities and further improve protein purity (**Figure 1**).

Previous studies have systematically investigated seven organic solvents, including isopropanol (IPA), n-butanol (nBuOH), ethanol (EtOH), methanol (MeOH), ethyl acetate (EcOAc), acetone (Ace), and acetonitrile (ACN), either individually or in binary mixtures, for the extraction of monoblock ELPs from bacterial cells or cell lysates [9-12]. Among these solvents, IPA or nBuOH-containing mixtures have demonstrated broad applicability to ELPs with diverse physicochemical properties. For example, IPA was effective in extracting the relatively hydrophilic ELPs with the sequence of (VPGSG)_n_, whereas a mixture of nBuOH and IPA at a 1:2 volume ratio was effective in extracting the more hydrophobic ELPs with the sequence of (VPGVG)_n_. Other solvent mixtures, including nBuOH/EtOH, EcOAc/EtOH, and IPA/EtOH, have been successfully employed to extract acidic, neutral, and basic ELPs, respectively. Based on these findings, we selected nine organic solvent formulations, including single solvents and binary solvent mixtures, and evaluated their extraction efficiencies for recovering ELP_BC_–K_8_D_4_ from the solid and liquid waste fractions generated during conventional ITC purification. The selected formulations included two individual solvents (IPA and EtOH) and seven binary solvent mixtures: nBuOH/IPA (1:2, v/v), nBuOH/EtOH (1:2, v/v), nBuOH/Ace (1:2, v/v), nBuOH/ACN (1:1, v/v), IPA/EtOH (1:1, v/v), IPA/Ace (1:1, v/v), and IPA/ACN (1:1, v/v).

Proteins extracted by organic solvents from the pellet fractions of bacterial lysates, the supernatant fractions generated during the hot spin of ITC, and the pellet fractions generated during the cold spin of ITC (**Figure 2**) were quantified using a NanoDrop 2000 spectrophotometer and analyzed by SDS-PAGE. The gels were stained with Coomassie Brilliant Blue G-250, imaged by a Bio-Rad ChemiDoc Imager, and subjected to densitometric analysis using Bio-Rad Image Lab software to determine protein yield and purity. The amount of recovered ELP_BC_–K_8_D_4_ (MW = 33.4 kDa) was calculated by multiplying the total protein amount by the relative intensity of the target protein band.

As shown in **Figure 3** and **Table 1**, ELP_BC_–K_8_D_4_ recovered from the pellet fractions of bacterial lysates (solid wastes) using nine different solvent formulations exhibited comparable purity but varying recovery yields. Among the tested solvent formulations, IPA, EtOH, and nBuOH/ACN (1:1, v/v) exhibited superior extraction efficiency, achieving ELP_BC_–K_8_D_4_ yields exceeding 60 mg/L of bacterial culture. In contrast, IPA-containing solvent formulations, including pure IPA, nBuOH/IPA (1:2, v/v), IPA/EtOH (1:1, v/v), and IPA/ACN (1:1, v/v), preferentially extracted ELP_BC_–K_8_D_4_ over contaminating bacterial proteins from the supernatant fractions generated during the hot spin of ITC (liquid wastes), yielding proteins with high purity. Among these formulations, pure IPA and IPA/ACN (1:1, v/v) achieved ELP_BC_–K_8_D_4_ recovery yields of approximately 30 mg/L, outperforming the other two IPA-containing mixtures. Notably, solvent formulations containing Ace or EtOH, including nBuOH/Ace (1:2, v/v), IPA/Ace (1:1, v/v), pure EtOH, and nBuOH/EtOH (1:2, v/v), exhibited lower extraction selectivity, resulting in ELP_BC_–K_8_D_4_ proteins with reduced purity. Minimal ELP_BC_ proteins were extracted from the pellet fractions generated during the cold spin of ITC (data not shown), suggesting protein loss mainly occurred in the hot spin of ITC for this specific ELP_BC_.

**Figure 3.**
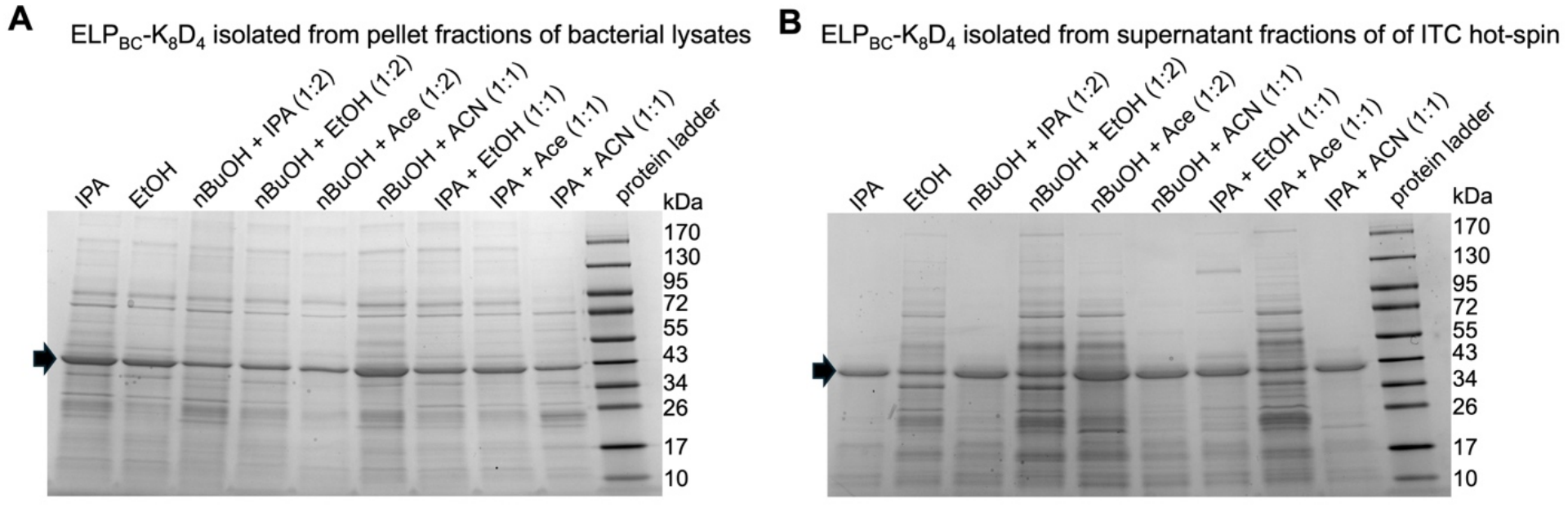
Organic solvent screening for the recovery of ELP_BC_-K_8_D_4_ conjugates from (A) insoluble pellet fractions of bacterial cell lysates (solid waste) and (B) liquid supernatant fractions of ITC hot-spin (liquid waste). Protein recovery and purity were evaluated by SDS-PAGE. The arrows indicate the bands for ELP_BC_-K_8_D_4_. IPA: isopropanol; EtOH: ethanol; nBuOH: n-butanol; Ace: acetone; ACN: acetonitrile.

### ELP_BC_–K_8_D_4_ recovered by organic solvent extraction retained their self-assembly capabilities

We further evaluated the self-assembly behavior of ELP_BC_–K_8_D_4_ recovered by organic solvent extraction from the solid and liquid waste fractions generated during ITC purification. The recovered ELP_BC_–K_8_D_4_ polymers self-assembled into micelles approximately 50 nm in diameter at 37 ºC in water, comparable to those formed by ELP_BC_–K_8_D_4_ purified through conventional ITC (**Figure 4**). These results indicate that organic solvent extraction preserves the thermoresponsive self-assembly properties of ELP_BC_–K_8_D_4_. This preservation is likely attributable to the intrinsically disordered nature of ELPs [14, 15], whose thermoresponsive behavior and self-assembly are primarily governed by their amino acid composition and block architecture rather than the maintenance of complex three-dimensional protein structures.

**Figure 4.**
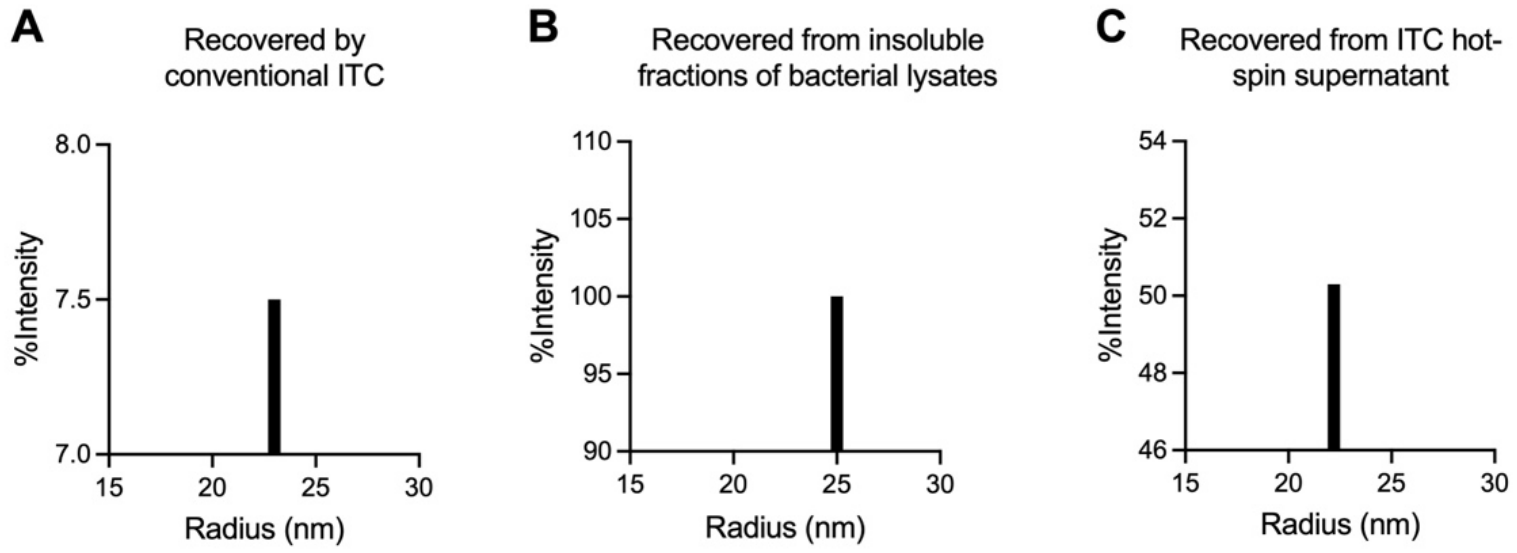
Hydrodynamic radii (R_h_) of ELP_BC_–K_8_D_4_ recovered by (A) conventional ITC, (B) organic solvent extraction using nBuOH + ACN (1:1, v/v) from the insoluble fraction of bacterial lysates (solid waste), or (C) organic solvent extraction using pure IPA from the discarded ITC hot-spin supernatant (liquid waste). R_h_ was measured by dynamic light scattering (DLS) at 37 °C. Notably, the critical micelle formation temperature of ELP_BC_–K_8_D_4_ is approximately 22 °C. nBuOH: n-butanol; ACN: acetonitrile; IPA: isopropanol.

### Fraction-specific organic solvent extraction improves ELP_BC_–K_8_D_4_ recovery and purity compared with direct extraction from crude bacterial lysates

We next investigated whether ELP_BC_–K_8_D_4_ could be efficiently recovered directly from crude bacterial lysates by organic solvent extraction, without prior fractionation by ITC. Previous studies have demonstrated that appropriately selected organic solvents can efficiently recover monoblock ELPs with high purity from crude bacterial lysates without prior separation of the soluble and insoluble fractions by centrifugation [9-12]. Accordingly, we evaluated the extraction efficiencies of the nine organic solvent formulations for recovering ELP_BC_–K_8_D_4_ directly from crude bacterial lysates, followed by an additional round of ITC as a polishing step. However, both the recovery yield and protein purity were substantially lower than those achieved through fraction-specific organic solvent extraction. Only 10–40 mg of ELP_BC_–K_8_D_4_ was recovered, with a protein purity below 30% (**Figure 5, Table 2**). Collectively, these findings demonstrate that the extraction efficiency and selectivity of organic solvents for ELP_BC_–K_8_D_4_ are fraction-dependent, highlighting the importance of separating the solid and liquid fractions and tailoring solvent formulations to their distinct physicochemical characteristics to maximize protein recovery and purity.

**Figure 5.**
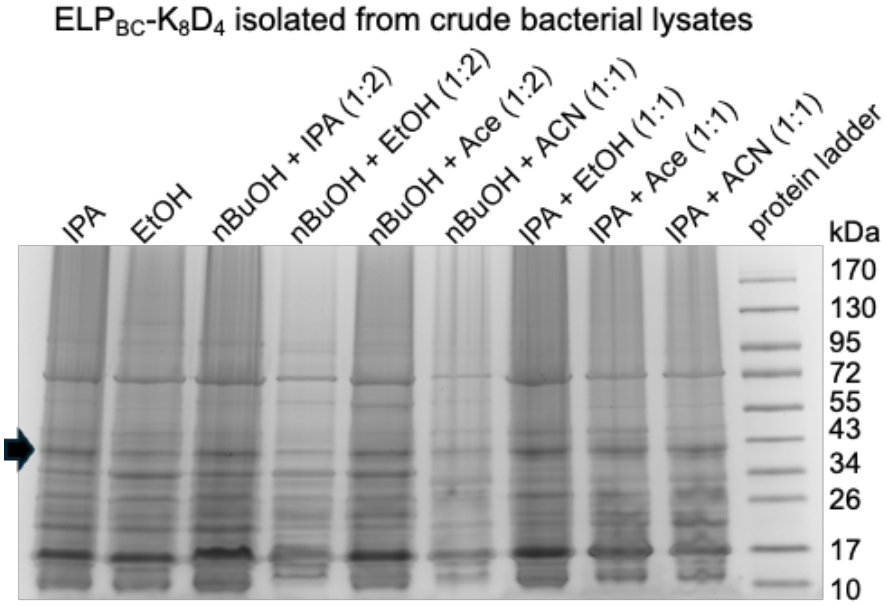
Organic solvent screening for the recovery of ELP_BC_-K_8_D_4_ directly from crude bacterial cell lysates. Protein recovery and purity were evaluated by SDS-PAGE. The arrow indicates the bands for ELP_BC_-K_8_D_4_. IPA: isopropanol; EtOH: ethanol; nBuOH: n-butanol; Ace: acetone; ACN: acetonitrile.

**Table 2.**
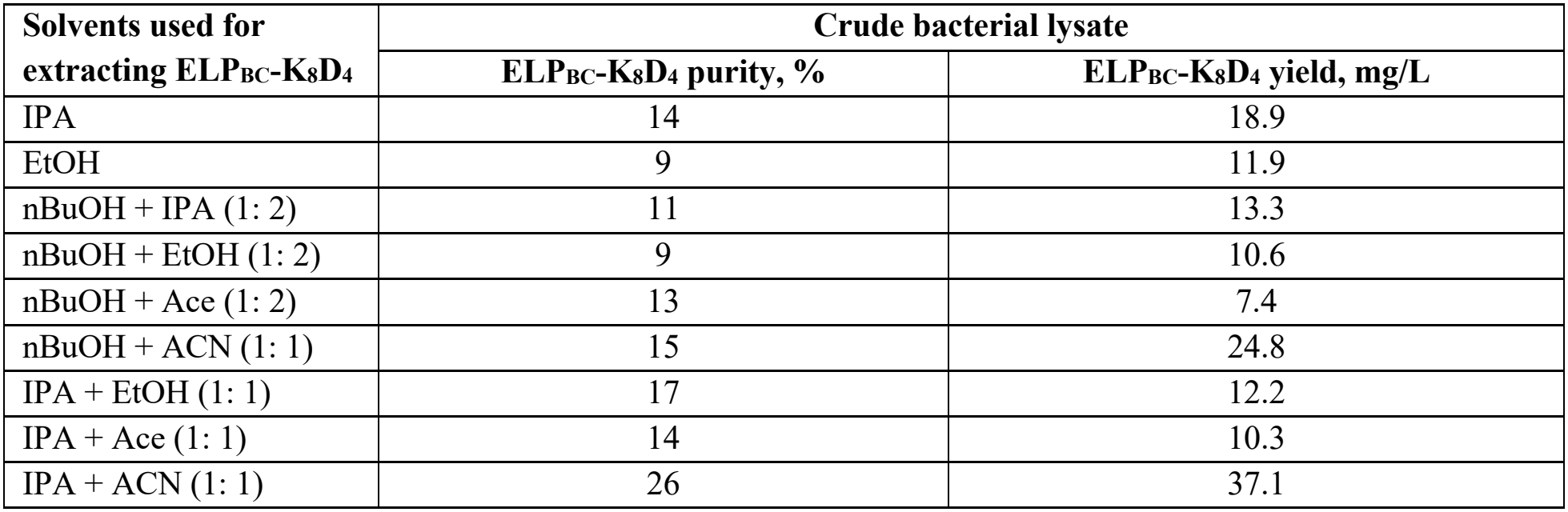
Purity and yield of ELP_BC_-K_8_D_4_ proteins collected from the crude bacterial lysate.

## Discussion

In summary, the integration of ITC with organic solvent extraction enabled efficient recovery of amphiphilic diblock ELPs containing highly hydrophobic and/or hydrophilic blocks, as exemplified by ELP_BC_–K_8_D_4_, which incorporates tryptophan (W) and valine (V) as guest residues in its hydrophobic block and serine (S) as the guest residue in its hydrophilic block. This integrated purification workflow recovered more than 90% of the residual ELP_BC_–K_8_D_4_ from fractions otherwise discarded during conventional ITC purification. Notably, ELP_BC_–K_8_D_4_ recovered from both discarded pellets and supernatants retained its thermoresponsive self-assembly properties, forming micelles approximately 50 nm in diameter at physiological temperature. Furthermore, fraction-specific organic solvent extraction achieved higher protein recovery and purity than direct extraction from crude bacterial lysates. Collectively, these findings establish an effective purification strategy for highly amphiphilic ELP_BC_s, whose purification by conventional ITC is particularly challenging owing to their intrinsic physicochemical properties. Specifically, highly hydrophobic ELP blocks can promote insoluble aggregate formation during recombinant expression in *E. coli*, whereas highly hydrophilic ELP blocks can hinder temperature-induced bulk aggregation during the ITC hot-spin step. Additionally, the formation of stable micelles may further contribute to protein retention in the discarded hot-spin supernatant (**Figure 2B**). By complementing conventional ITC with fraction-specific organic solvent extraction, this integrated strategy addresses these limitations, minimizes protein losses, and substantially improves the recovery of highly amphiphilic ELP_BC_s while preserving their functional self-assembly properties.

Hydrophobic ELP blocks incorporating aliphatic guest residues, such as valine (V), leucine (L) and isoleucine (I), or aromatic guest residues, such as tyrosine (Y), phenylalanine (F), and tryptophan (W), are particularly attractive for constructing amphiphilic ELP_BC_s that self-assemble into micelles with enhanced core stability. Such stability can arise from strengthened hydrophobic interactions and, in the case of aromatic guest residues, additional π–π interactions. However, highly hydrophobic ELP blocks often exhibit transition temperatures below 25 °C, predisposing ELPs containing these blocks to the formation of insoluble aggregates or inclusion bodies during recombinant expression in *E. coli*. For example, monoblock ELPs with the sequence (VPGIG)_n_ exhibit transition temperatures of 18.6, 12.4, and 11.7 °C for n = 20, 40, and 80, respectively [16]. Similarly, leucine-containing ELPs, (VPGLG)_n_, exhibit relatively low transition temperatures of approximately 10–15 °C [17]. In contrast, the less hydrophobic (VPGVG)_n_, with n ranging from 20 to 80, exhibits substantially higher transition temperatures of approximately 30–60 °C, depending on polymer chain length and concentration [18, 19]. The increased propensity of highly hydrophobic ELPs to form insoluble aggregates during recombinant expression poses a major challenge to conventional ITC purification, which primarily recovers ELPs from the soluble fraction of bacterial lysates. Consequently, a substantial proportion of the expressed ELPs may be discarded with insoluble cellular debris during the initial lysate clarification step. This limitation is supported by SDS–PAGE analysis demonstrating the presence of residual (VPGVG)_n_ in the insoluble fraction of bacterial lysates that is routinely discarded during conventional ITC purification [8]. Compared with ELPs containing valine (V) as the guest residue, the incorporation of isoleucine (I) or leucine (L), which have longer aliphatic side chains, or aromatic residues such as tryptophan (W), phenylalanine (F), and tyrosine (Y), which can promote π–π stacking interactions [20, 21], may increase the propensity of ELPs to form insoluble aggregates during recombinant expression in *E. coli*.

Several strategies have been developed to improve the recovery of highly hydrophobic ELPs. One approach involves the fusion of (VPGIG)_n_ to maltose-binding protein (MBP), a solubility-enhancing protein tag, to mitigate intracellular aggregation during recombinant expression. Following enzymatic cleavage of the fusion tag, the released ELPs were purified by ITC, increasing the yields from 10–30 mg/L to 66–127 mg/L [22]. An alternative approach employs denaturant-assisted solubilization to recover ELPs from the insoluble fraction of bacterial lysates. For example, histidine-tagged ELPs were solubilized using 8 M urea and subsequently purified by denaturing nickel-affinity chromatography followed by ITC, achieving yields of 250– 660 mg/L [17, 23]. Similarly, tyrosine-containing ELPs with the sequence (VPGXG)_45_, where X = V: Y at a ratio of 2: 1, have been reported to form inclusion bodies. Treatment with 4 M urea during downstream processing facilitated the solubilization of these aggregates, enabling subsequent purification by ITC or immobilized metal affinity chromatography (IMAC) [24]. Although solubility-enhancing fusion tags and denaturant-assisted solubilization can improve ELP recovery, these strategies introduce additional processing steps, including enzymatic tag cleavage, chromatographic separation, and denaturant removal, thereby increasing the complexity and duration of downstream purification. Organic solvent extraction represents an alternative strategy for the rapid and efficient recovery of poorly soluble ELPs and their conjugates [9-12]. Unlike many globular proteins, whose biological activities depend on precisely folded tertiary structures, ELPs are intrinsically disordered protein polymers [14, 15], making them particularly amenable to solvent-based extraction without necessarily compromising their characteristic phase-transition and self-assembly behavior.

In this study, we demonstrate that amphiphilic ELP_BC_s containing hydrophobic blocks with tryptophan (W) and valine (V) as guest residues exhibit a strong propensity to form insoluble aggregates during recombinant expression in *E. coli*. Selected organic solvents enabled efficient recovery of ELP_BC_-K_8_D_4_ conjugates from the insoluble fractions of bacterial lysates. Specifically, pure IPA, pure EtOH, and nBuOH/ACN (1:1, v/v) efficiently recovered ELP_BC_–K_8_D_4_ from the discarded solid fractions, achieving higher extraction yields than the other solvent formulations tested. However, additional purification steps, such as further rounds of ITC or chromatography, are required to achieve sufficient protein purity for downstream biological applications.

Another major factor limiting ELP_BC_ recovery during ITC is protein loss in the discarded hot-spin supernatants and cold-spin pellets due to incomplete precipitation and resolubilization, respectively (**Figure 2**). Although increasing the number of ITC cycles can improve protein purity, repeated cycles may result in substantial cumulative protein losses. One study reported an approximately 42% loss of an ELP with the sequence (VPGXG)_40_, where X = K: V: F = 5: 4: 1, during a single ITC cycle. In this study, salt-induced aggregation was performed using 2 M NaCl at 37 °C for 10 min, followed by resolubilization in ice-cold PBS at 4 °C for 30 min. Protein losses in the discarded hot-spin supernatant and cold-spin pellet were 15.3% and 26.6%, respectively [25]. Another study reported substantial losses of a hydrophobic ELP with the sequence (VPGXG)_45_, where X = V: Y = 2: 1, during a single cold-spin step, with protein losses increasing from 17% to 34% as the cold-spin duration increased from 2 to 30 min [24]. Additionally, several studies have documented ELP losses during hot-spin steps involving salt-induced aggregation with 1–3 M NaCl at temperatures ranging from room temperature to 37 °C. Such losses have been observed for monoblock ELPs with various guest residue compositions, including X = V, X = V: A: G = 5: 2: 3, X = K: V: F = 5: 4: 1, and X = I: K = 4: 1 [3, 8, 26]. For ELPs with a guest residue composition of V: A: G = 5: 2: 3 fused to different proteins, losses of 5–20% of the active fusion proteins were reported after each ITC cycle [27]. Overall, highly hydrophilic ELPs are more likely to remain soluble under conventional hot-spin conditions, whereas highly hydrophobic ELPs are prone to forming persistent aggregates that resist complete resolubilization upon cooling. These challenges may be particularly pronounced for amphiphilic diblock ELPs, in which hydrophilic blocks can stabilize self-assembled micellar nanoparticles, thereby hindering temperature-induced bulk aggregation during the hot-spin step, while hydrophobic blocks can promote persistent intermolecular associations that impede aggregate dissociation during the cold-spin step. Consequently, substantial amounts of ELP_BC_s may be inadvertently discarded in both hot-spin supernatants and cold-spin pellets, leading to cumulative protein losses and progressively reduced recovery yields over successive ITC cycles.

For ELP_BC_–K_8_D_4_, substantial protein loss occurred in the supernatants discarded during the ITC hot-spin step, indicating that salt-induced aggregation with 3-5 M NaCl followed by incubation at 65 °C for 15 min, although sufficient to precipitate many other ELPs, failed to induce complete bulk phase separation and precipitation of ELP_BC_–K_8_D_4_. This incomplete precipitation may be attributed to micelle formation and the high hydrophilicity of the (VPGSG)_n_ block, which may retain favorable interactions with water under these conditions, thereby stabilizing micellar assemblies and hindering their further association into larger insoluble aggregates. To address this limitation, we employed organic solvent extraction to recover ELP_BC_–K_8_D_4_ from the discarded hot-spin supernatants. Our results demonstrate that both pure IPA and the binary solvent mixture IPA/ACN (1:1, v/v) enabled efficient and selective extraction of ELP_BC_–K_8_D_4_ from these liquid waste fractions, achieving high recovery yields and protein purity.

Another important finding of this study is that separating bacterial lysates into soluble and insoluble fractions prior to organic solvent extraction substantially improves both the recovery and purity of amphiphilic ELP_BC_s, in contrast to previous studies demonstrating efficient extraction of monoblock ELPs directly from crude bacterial lysates. This difference may arise from the distinct molecular architecture and self-assembly behavior of amphiphilic ELP_BC_s, whose spatially segregated hydrophobic and hydrophilic blocks enable them to adopt different physical states, including soluble unimers, micellar assemblies, and insoluble aggregates. These physical states, together with differences in hydration, salt content, and bacterial contaminants between the soluble and insoluble fractions, may influence protein–solvent interactions and extraction selectivity. Consequently, a single solvent formulation may be insufficient to simultaneously maximize protein recovery and purity from both fractions.

Future studies should extend this fraction-specific organic solvent extraction strategy to a broader range of ELP_BC_s and their conjugates with hydrophilic or hydrophobic peptide ligands. Systematic investigation of how guest residue composition, individual block length, hydrophobic-to-hydrophilic block ratio, and the physicochemical properties of conjugated peptide ligands influence solvent-dependent extraction efficiency and selectivity would facilitate the identification of optimal solvent formulations for structurally diverse ELP_BC_s. Furthermore, establishing relationships between ELP_BC_ molecular architecture, self-assembly behavior, and solvent-dependent extraction performance could provide guiding principles for rational solvent selection, reducing the need for extensive empirical screening. Such advances could facilitate the development of broadly applicable and scalable purification strategies for ELP_BC_-based therapeutic peptide/protein conjugates that are otherwise challenging to purify using conventional ITC.

## Data Availability

The data are available from the corresponding author upon request.

## Author Contributions

CV, CW, and AH conducted all the experiments and analysis. CV drafted the manuscript and JW edited and reviewed the manuscript.

## Acknowledgement

This work was funded by National Institutes of Health R37CA299228-01A1 (JW).

